# Non-structural carbohydrate pools suggest nitrogen limitation of photosynthesis in drought-limited boreal forest

**DOI:** 10.64898/2026.11.25.769191

**Authors:** Choimaa Dulamsuren, Dugersuren Amarjargal, Gurbazar Byamba-Yondon

## Abstract

Boreal forests were commonly known to be limited in their productivity by low temperatures and low nitrogen (N) availability. Recently, evidence has accumulated that an increasing boreal forest area has switched from temperature limitation to drought limitation. Co-limitation by N in drought-limited boreal forests is hardly studied. Therefore, the Dry Boreal Forest Long-Term Nitrogen Fertilization Experiment (DryBoreal-LTNE) has been set up in drought-limited southern boreal forest of Mongolia, where natural mature forests of *Larix sibirica* are fertilized with 0, 6.25, 12.5, and 25 kg N ha^-1^ a^-1^ in an area that is thought to received ca. 1–2 kg N ha^-1^ a^-1^ from atmospheric deposition. In the second year of fertilization, we analyzed non-structural hydrate concentrations (NSC) in foliage, stem phloem and branch and stem xylem. Concentrations of soluble sugars in foliage and young distal branches increased with increasing doses of N fertilization, pointing to a strong limitation of photosynthesis by low ambient N supply. By contrast, NSC concentrations in old branches, stem sapwood and heartwood, which are plant parts for long-term NSC storage, decreased especially due to low N fertilization. This finding indicates the mobilization of NSC for supporting increased N uptake, increased synthesis of chlorophylls and proteins, and eventually growth. Conversely, it suggests that NSC were partly allocated to the wood, because N limited the use of assimilates for metabolite synthesis.

## 1. Introduction

Boreal forests experience strong changes due to global climate change, as they are influenced by the rapidly warming Arctic due to their location south of the tundra biome (Dial et al. 2024). These changes include permafrost thaw, increased wildfire, northward migration of herbivores and pathogens (Gauthier et al. 2015), and physiological stress by increased drought that leads to reduced productivity and increased tree mortality (Dulamsuren et al. 2010; Liu et al. 2013; Zhang et al. 2020). Only under sufficient water supply, preferentially at polar and alpine forest lines, boreal forests benefit from increased temperatures (Devi et al. 2020). Remote-sensing studies of vegetation greenness and dendrochronological work demonstrate that boreal forests increasingly switch from the limitation of productivity by low temperatures to limitation by drought (Buermann et al. 2014), mainly due to increases in the atmospheric vapor pressure deficit (VPD) (Dulamsuren et al. 2013; Babst et al. 2019).

Due to the cold climate, the Arctic tundra and boreal forests share a co-limitation of vegetation productivity by nitrogen (N) in addition to the limitation by low temperatures (Mäkipää et al. 1998; Strömgen & Linder 2002; Hyvönen et al. 2008; Boeraeve et al. 2025). While this co-limitation is well-studied, not much is known to what extent N limitation remains effective in drought-limited boreal forests (Dulamsuren & Hauck 2026). In a stable isotope study, the productivity of drought-limited *Larix sibirica* forests at the southern edge of the boreal forest in Central Asia was shown to be influenced by local differences in N supply (Dulamsuren & Hauck 2021). The spatial variability in N supply between different forest stands was due to differences in the grazing pressure by unfenced livestock (Hauck & Lkhagvadorj 2013; Dulamsuren & Hauck 2021). Increasing local N deposition from the animals resulted in increased interannual variability of radial stem increment and increased missing ring frequency. The most likely explanation for these results is an influence of N availability on stomatal conductance (*g*_s_). High N supply partly decouples the control of *g*_s_ from water availability (Ghashghaie & Saugier 1989; Chapin 1991; Broadley et al. 2001). In many, but not all plants (Goldstein et al. 2013), it extends the periods of stomatal opening during drought causing faster growth under moderate drought at the cost of lowered tissue hydration (Liao et al. 2022; Hauck & Dietrich 2025; Zhou et al. 2026). If a drought spell intensifies, the initial advantage of increased growth can turn into a disadvantage causing low annual stem increment or even failure of wood formation, which manifests in increased missing ring frequency. The alternating occurrence of phases with increased growth at moderate drought and reduced or absent growth during intense drought in well N-supplied trees is assumed to result in increased interannual variability of stem increment, which can be measured as mean sensitivity (or comparable parameters) in tree-ring analysis (Dulamsuren & Hauck 2021).

While the results of Dulamsuren & Hauck (2021) were based on a combination of stable isotope and tree-ring analyses along existing gradients of N availability, we set up a long-term N fertilization experiment (Dry Boreal Forest Long-Term Nitrogen Fertilization Experiment, DryBoreal-LTNE) in the southern boreal forest of Mongolia to study the ecophysiological mechanisms behind the interaction of water and N availability in drought-limited boreal forests. From temperate forests, several responses of trees to high N availability are known that reduce drought tolerance. High N deposition was shown to reduce foliar δ^13^C signatures and intrinsic water-use efficiency (WUE_i_) in several tree species, pointing, like in the boreal *Larix sibirica* (Dulamsuren & Hauck 2021), to increased *g*_s_ under high N supply (Dietrich et al. 2025a; Hauck & Dietrich 2025). Some species responded to high N supply with reduced root/shoot ratios (Ågren & Franklin 2003; Dziedek et al. 2017; Dietrich et al. 2025b) and changes in root morphology and mycorrhization (Dietrich et al. 2025b; Tresch et al. 2025). If increases in *g*_s_ and N availability are used for investments in the photosynthetic apparatus, they can be used to increase photosynthetic capacity (*A*_max_) (Fleischer et al. 2013; Evans & Clarke 2019; Lu et al. 2022).

There are different methodologies, which can be used to capture how N supply affects different aspects of tree C relations: Chlorophyll fluorescence analysis is used to examine the light reaction of photosynthesis, measurements of the CO_2_/H_2_O gas exchange to quantify CO_2_ assimilation in the Calvin cycle, determination of δ^13^C signatures to assess WUE_i_ as a sum parameter over a longer period, and measurements of biomass increment (including tree-ring analysis) to analyze how much C is spent in the production of new biomass. Non-structural carbohydrates (NSC) pools that consist of soluble sugars and starch are analyzed to quantify the proportion of assimilates that is not immediately allocated to biomass, but is found in various tissues, because C has just been assimilated in the leaves, is transported in the phloem, is involved in biochemical reactions or is stored as C reserves in various tissues that differ in residence time (Hartmann & Trumbore 2016). In the present paper, we focus on the effects of N fertilization on NSC concentrations in foliage and stem phloem as plant parts that are closely linked with current C assimilation and assimilate transport. Furthermore, we analyzed NSC concentrations in the wood of stem xylem (sapwood, heartwood) and young and old branches, which represent tissues where NSC are consumed and stored (Hartmann & Trumbore 2016; Martínez-Vilalta et al. 2016). While young distal branches store NSC of the current production for days, NSC storage in old branches and stems can last for months or even years (Hartmann & Trumbore 2016; Herrera-Ramírez et al. 2020; Helm et al. 2024).

Assimilating as much CO_2_ as possible is principally an advantage for plants, as it provides opportunities for growth, primary metabolism, and the synthesis of secondary metabolites needed for the response to various abiotic and biotic stresses. However, high stocks of NSC either can mean than the plant is well equipped with assimilates or, alternatively, that an environmental factor like drought or temperature inhibits growth (Hoch et al. 2002). In the southern boreal forests under the highly continental climate of Mongolia, where the DryBoreal-LTNE experiment has been established in forests of *Larix sibirica*, both drought and low soil temperatures have been shown to inhibit cambial cell division and elongation and consequently biomass increment (Dulamsuren et al. 2011, 2023b).

Trees growing under seasonal climates usually accumulate NSC at the end of the growing season for the production of new foliage and new wood at the start of the next growing season (Hoch et al. 2003; Villar-Salvador et al. 2015; Arzac et al. 2026). NSC pools form the material basis for the temporal autocorrelation in tree-ring series and for the common observation that tree-width often responds to climate extremes with a delay of 1 year, because the previous year’s weather conditions decide on the NSC pools that are available for growth at the start of the next growing season (von Arx et al. 2017). Such links between NSC pools and annual stem increment have already been demonstrated for boreal *L. sibirica* forests of Mongolia (Dulamsuren et al. 2023a). NSC pools can also influence drought resistance by providing C to form osmotically active substances (Nardini et al. 2011; Yoshimura et al. 2016; Ozturk et al. 2021) and for primary metabolism during drought, which allows the tree to avoid C starvation in periods of long-lasting stomatal closure (He et al. 2020).

Direct responses of NSC concentrations to N supply were mainly studied in fertilization trials with agricultural crop plants (Wu et al. 2019; Cao et al. 2020), herbs (Wang et al. 2019), and tree regeneration (Wu et al. 2021) and provided diverse results that cannot be transferred to mature forest trees (Hartmann et al. 2018). Studies of long-term effects of N fertilization on NSC concentrations in mature trees are extremely rare and seem to lack from boreal forests (Li et al. 2018, 2020). In a long-term experiment in a subtropical forest of China, Huang et al. (2021) found increases in the NSC pools of *Castanopsis chinensis* and *Pinus massoniana* after 13 years of fertilization with doses as high as 100–150 kg N ha^-1^ a^-1^.

Based on the previous results by Dulamsuren & Hauck (2021) from drought-limited *Larix sibirica* forests and on the results by Huang et al. (2021) from subtropical forest, we tested the hypothesis (1) that N fertilization increases NSC concentrations in needles and stem phloem of *L. sibirica*. Increased NSC concentrations in the needles would support the assumption of increased stomatal opening (potentially connected with increases in *A*_max_) at high N supply in *L. sibirica*, whereas increased NSC concentrations in the stem phloem could be due to both increased *g*_s_ and increases in the leaf area. Based on the effects of differences in local N availability on the interannual variability of stem increment in *L. sibirica* observed by Dulamsuren & Hauck (2021), we tested the hypothesis (2) that NSC concentrations also increase with increasing N fertilization in the stem and branch wood of *L. sibirica*, which represents the consumption and storage side in the tree’s NSC pools.

## 2. Materials and methods

### 2.1. Study area

The study was carried out at the southern edge of the Central Asian/southern Siberian boreal forest region in the Khangai Mountains, northern-central Mongolia near the city of Jargalant (48°44’ N, 100°46’ E, 1600 m a.s.l.), Arkhangai district. Forests in the area are strongly dominated by *Larix sibirica* Ledeb. and mostly limited to north-facing mountains slopes, whereas south-facing slopes are too dry for forest and usually covered with grassland. There is no systematic forest management in the region that includes planned reforestation or thinning, but forests are sporadically used for selective logging of dead trees. The study region has been selected, because it is located in a very remote area and unaffected by local or regional pollution sources.

### 2.2. Climate of the study area

Mongolia’s boreal forest region has a highly continental with cold, dry winters that result from the stable position of the Siberian anticyclone over Lake Baikal, widespread subzero mean annual temperatures, and a short summer with variable precipitation that are received when the Siberian anticyclone weakens and gives way to the inflow of moist airmasses from the westerlies.

Long-term climate data for our study region was obtained as modeled data (1940–2025) from Copernicus ERA5 re-analysis data (https://cds.climate.copernicus.eu). Monthly mean air temperature at 2 m and monthly sums of precipitation were downloaded as averages for the grid field of 48.5 – 49.0 °N and 100.5 – 101.0 °E. The R package ‘ecmfr’ 2.0.3 was used for the download of ERA5 data in grib format and the R package ‘terra’ 1.9-11 was used for processing and converting grib data. We corrected precipitation sums for overestimation that are inherent in the ERA5 data for summer precipitation in continental areas (Lavers et al. 2022; Soci et al. 2025) by linear regression with CRU TS 4.04 data edited by the Climate Research Unit of the University of East Anglia, Norwich and the Met Office in Exeter, UK (https://climexp.knmi.nl) for 1940–2023 using the function *y* = 0.679*x*-0.6466.

The mean annual temperature (1940–2025) of −1.7±0.1 has increased at a rate of 0.31 K decade^-1^ since 1940 and 0.34 K decade^-1^ since 1970. Mean July temperature was 15.1±0.2°C and mean January temperature was −20.6±0.3°C. Mean annual precipitation amounted to 327±6 mm a^-1^. Based on the linear regression line, mean annual precipitation has experienced a decline from 361 mm a^-1^ to 293 mm a^-1^ by 68 mm or at a rate of 8 mm decade^-1^ since 1940.

In every study plot (*N*=20), we recorded stand microclimate below the canopy every 1 h using three randomly distributed with HOBO U23 ProV2 temperature/relative humidity data loggers (Onset Computer Cooperation, Bourne, Massachusetts, USA). These loggers were mounted at a height of 2 m at the north side of *L. sibirica* trees. Air temperature (*T*) and relative humidity (RH) were used to calculate the atmospheric vapor pressure deficit (VPD, in kPa) with the Magnus-Tetens equation VPD = (0.61078 kPa × exp((17.27 *T*)/(*T* + 237.3))) × (1 - (RH/100)) for vapor pressures over fluid water (Anyadike 1984). The results for 2025 are compiled in Fig. 1.

**Fig. 1.**
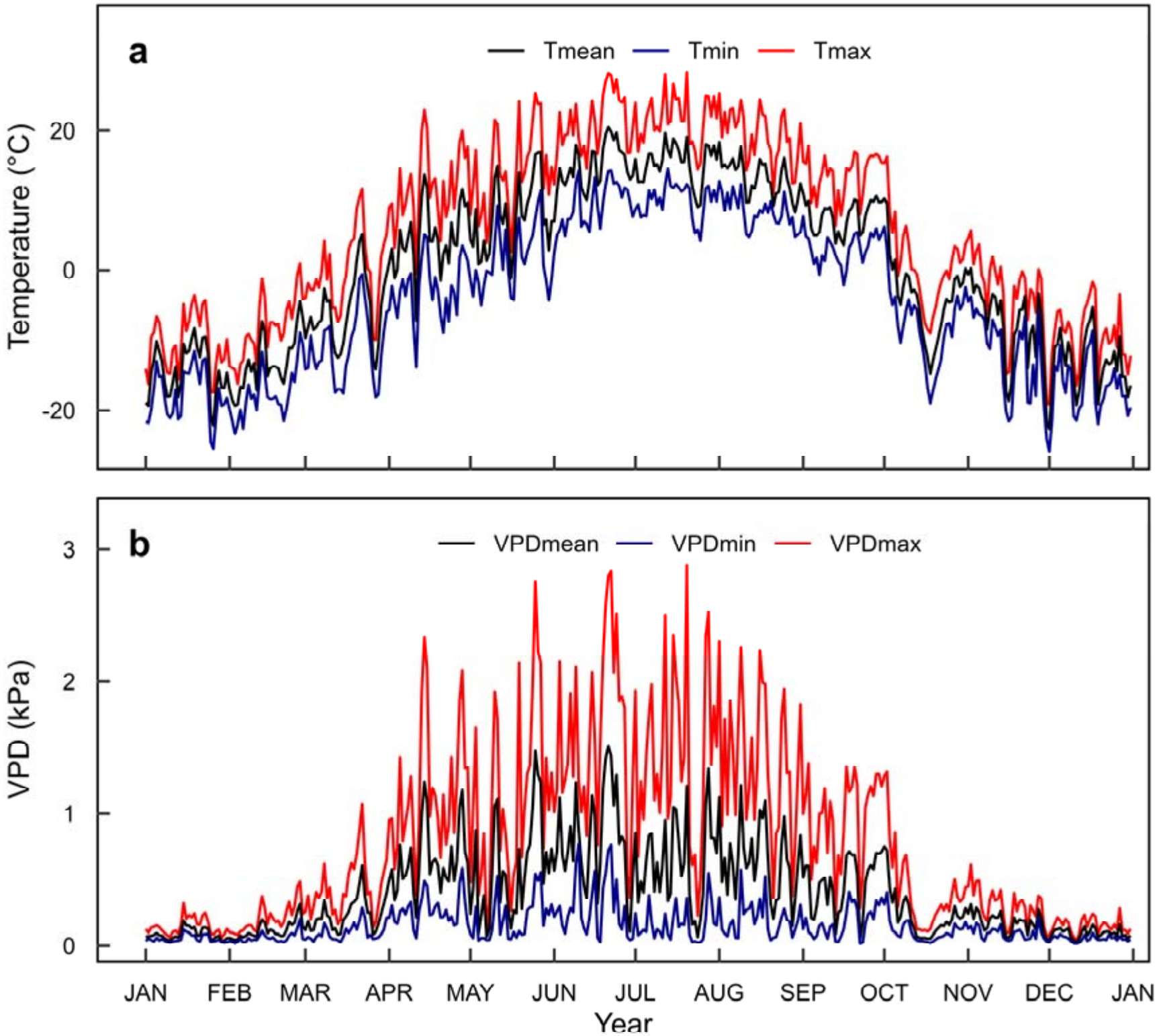
Stand microclimate measured below the canopy at 2 m height in 2025: (a) air temperature, (b) VPD. Values based on 3 loggers on 20 plots including 5 sites each with 4 fertilization treatments (N0–N3).

### 2.3. Atmospheric N deposition

Detailed records of wet and dry N deposition from Mongolia are rare. In a global survey, total atmospheric N deposition in Mongolia was roughly estimated as 1–2 kg N ha^-1^ a^-1^ (Rubin et al. 2023) and is thus more in the lower range of the total variation in N deposition (ca. 0.5–3 kg N ha^-1^ a^-1^) of most of Eurasia’s and North America’s boreal forest regions (Popova et al. 2013; Rubin et al. 2023). This is in line with a likewise rough estimate of 1.5 kg N ha^-1^ a^-1^ by Mgelwa et al. (2024). Hence, at the present state of knowledge, a minimum deposition of 1–2 kg N ha^-1^ a^-1^ (Rubin et al. 2023; Mgelwa et al. 2024) should be assumed for our study region. Higher records of N deposition from dry western Mongolian grasslands of 6.8 kg N ha^-1^ (Lv et al. (2019) are probably influenced by transborder deposition from China, where N deposition is similar in grasslands on both sides of the national border region (Lv et al. 2019; Li et al. 2021), but considerably higher in most parts of the country (Rubin et al. 2023). In the urban area of Mongolia’s densely populated and air-polluted capital Ulan Bator (Hauck 2008; Hauck et al. 2016), total N deposition amounts to 3.3 kg N ha^-1^ a^-1^, with 2.6 kg N ha^-1^ a^-1^ accounting for dry deposition (NH_3_: 2.4 kg N ha^-1^ a^-1^; NO_x_: 0.2 kg N ha^-1^ a^-1^) and 0.7 kg N ha^-1^ a^-1^ for wet deposition (NH_4_^+^: 0.4 kg N ha^-1^ a^-1^; NO_3_^-^: 0.3 kg N ha^-1^ a^-1^) (Ban et al. 2022).

### 2.4. Study design

The Dry Boreal Forest Long-Term Nitrogen Fertilization Experiment (DryBoreal-LTNE) is designed as a long-term N fertilization experiment, which has been set up by the Chair of Applied Vegetation Ecology (Faculty of Environment and Natural Resources, University of Freiburg, Germany) in 2024 (Table 1). It consists of an unfertilized control (treatment N0; 0 kg N ha^-1^ a^-1^) and three N fertilization treatments (N1 to N3 with 6.25, 12.5, and 25 kg N ha^-1^ a^-1^). The experiment is replicated five times on the plot level, with 5 clusters of N0 to N3 plots distributed over north-facing mountain slopes of a rectangular research area of 15 km in latitude × 5 km in longitude at a mean distance between study sites of 8.7±1.9 km and at an elevation of 1725–1840 m a.s.l. Each of the 20 plots has a size of 20 m × 20 m.

**Table 1.** Design of Dry Boreal Forest Long-Term Nitrogen Fertilization Experiment (DryBoreal-LTNE).

| Category | Specification |
|---|---|
| **Treatments** |  |
| N0 | 0 kg N ha<sup>-1</sup> a<sup>-1</sup> |
| N1 | 6.25 kg N ha<sup>-1</sup> a<sup>-1</sup> |
| N2 | 12.5 kg N ha<sup>-1</sup> a<sup>-1</sup> |
| N3 | 25 kg N ha<sup>-1</sup> a<sup>-1</sup> |
| **Application of fertilizer** | Urea dissolved in 120 l water per plot and treatment (N0 only water)<br>Two treatments per year with 0, 3.125, 6.25, 12.5 kg N ha<sup>-1</sup><br>June and August |
| **Start of experiment** | June 2024 |
| **Replication** | 5 clusters of N0–N3 plots of 20 m × 20 m |

The fertilizer is applied as urea (CH_4_N_2_O). Half of the annual dose is applied in June and the other half in August. The growing season lasts from late May to September. The urea is dissolved in 120 l of water per plot. On the control plots (N0), 120 l without fertilizer are applied to avoid that data are biased by an irrigation effect.

### 2.5. Sampling of plant material

Field sampling of plant material from different organs of mature *L. sibirica* trees took place in June, July, and August 2025. We sampled three mature trees per sample plot. One major branch per tree was collected from the sun crown with a Notch Big Shot slingshot (Notch Equipment, Greensboro, North Carolina, USA), which permitted the access to branches of the complete height of the *L. sibirica* trees. Branch samples were separated into needles as well as young distal twigs of the present and the previous year and old branches that were 2 to 4 years old. Stemwood and stem phloem were sampled by taking cores with an increment borer of 5 mm inner diameter (Haglöf, Långsele, Sweden). Right after returning from the field, on the day of collection, samples were treated in a microwave at 600 W for 90 s to devitalize all living tissues. Samples were afterwards air-dried. The wood core samples from the stem were separated into dead bark (discarded), phloem, sapwood, and heartwood under the dissecting scope. The stem phloem had to be pooled from all three replicate sample trees per plot in order to obtain a sufficient amount of material for sample processing. The analyses of branches was targeted to the wood. Because the careful removal of bark and phloem is very time-consuming in thin branches of *Larix*, we confined bark and phloem removal to 30 young and 33 branches, where we analyzed samples with and without bark and phloem from the same branch separately to establish linear regression functions. Otherwise, we only analyzed branch samples including bark and phloem. We preferred this method, as we could focus on very careful sample preparation in these limited number of samples and expected (despite the uncertainty from regression analysis) more accurate results compared to removing bark and phloem from all samples. The regression equations were (1) *y* = 0.8285 *x* + 0.853, *r*=0.52, *P*<0.001 (soluble sugars, old branches), (2) *y* = 1.2031 *x* + 1.471, *r*=0.91, *P*<0.001 (starch, old branches), (3) *y* = 0.4257 *x* + 3.9264, *r*=0.31, *P*=0.04 (soluble sugars, young branches), (2) *y* = 1.7902 *x* – 1.0983, *r*=0.78, *P*<0.001 (starch, young branches).

### 2.6. NSC analyses

The analysis of NSC included the measurement of the concentrations of free sugars (glucose, fructose, sucrose) and starch after ethanol extraction (80% at 90 °C for 10 min) of the homogenized plant material (Landhäusser et al. 2018). Extracts were centrifuged at 13000 g for 1 min at room temperature. Supernatants were used for the analysis of free sugars, whereas pellets were subjected to two further iterations of ethanol extraction and centrifugation to remove residual sugar extract from the pellet and then used for starch analysis. After the ethanol had been evaporated from the supernatant, the remnant was dissolved in deionized water at 90°C, cooled down to room temperature and then centrifuged at 13000 g for 1 min. Free sugar concentrations were determined enzymatically through the reduction of NAD^+^ to NADH by glucose-6-phosphate. This reaction is catalyzed by glucose-6-phosphate dehydrogenase and the change in NADH concentration was recorded as increase in absorbance at λ=340 nm using a microplate reader (Thermo Fisher Scientific, Multiskan FC Microplate Reader, Waltham, Massachusetts, USA). Sucrose was converted to glucose and fructose with invertase. Hexokinase was used to phosphorylate glucose and fructose to glucose-6-phosphate and fructose-6-phosphate, respectively; the latter was converted to glucose-6-phosphate with isomerase. Starch was broken down into glucose in two consecutive steps: first, α-amylase was added to the starch pellet and incubated at 85 °C, cooled to room temperate and afterwards centrifuged at 13000 g for 1 min. Amyloglucosidase was added to the supernatant, incubated at 55 °C and then also cooled to room and centrifuged at 13000 g for 1 min. The resulting glucose solution was phosphorylated and then treated like the free sugar samples for further analysis. Three replicate measurements were made per extract and the results averaged. All concentrations presented in the paper refer to glucose equivalents. Glucose and fructose were used as standards. All biochemicals were obtained from Sigma-Adrich (St. Louis, Missouri, USA).

### 2.7. Statistical analyses

Arithmetic means ± standard errors (SE) are given throughout the paper. All statistical analyses were done in R 4.4.1. Linear mixed-effects modeling was carried out using the R package ‘lme4’ 1.1-35.5. Numeric predictors were rescaled before analysis in mixed-effects models by subtracting the sample mean from the individual values and dividing the result by the sample’s standard deviation using the ‘scale’ function in R. The fertilization levels was included as a continuous numeric predictor (in kg N ha^-1^ a^-1^) or categorial variable (N0, N1, N2, N3) in the regression models. SE and *P* values were calculated after bootstrapping with 5000 iterations. Multicollinearity was checked during predictor selection with the R package ‘performance’ 0.12.4. Except for a model that analyzed the allocation of NSC to soluble sugars and starch in different plant organs and tissues, where a variance inflation factor (VIF) of 5.8 was accepted, the VIF amounted otherwise 1.0. The R package ‘DHARMa’ 0.4.6 was used to check the normal distribution of model residuals with quantile-quantile plots. Multiple comparisons of means were done by calculating Duncan’s multiple range test with R package ‘agricolae’ 1.3-7.

## 3. Results

### 3.1. NSC concentrations in different plant organs and tissues

Across all investigated organs and tissues, soluble sugars and starch contributed similarly to total NSC (TNSC) concentrations in *Larix sibirica* in our samples collected during summer from June to August (Table 2). The regression estimate for overall starch vs. soluble sugars concentrations was not significant (*P*=0.14) in mixed-effects modeling (Table 2). The lack of an overall difference between sugars and starch concentration was primarily due to a lack of such difference stem phloem, stem sapwood and the wood of old branches. In the foliage, in the wood of young branches, and in heartwood, the TNSC pool was dominated by soluble sugars (Table 2).

**Table 2.** Linear mixed-effects model analyzing the allocation of NSC glucose equivalents to soluble sugars and starch in different plant organs and tissues^a^.

| Parameter | Estimate | SE | *P* | CI |  |
|  |  |  |  | 2.5% | 97.5% |
|---|---|---|---|---|---|
| Fixed effects: |  |  |  |  |  |
| (Intercept)<sup>b</sup> | 0.512 | 0.080 | <0.001 | 0.356 | 0.669 |
| Starch | –0.150 | 0.100 | 0.14 | –0.349 | 0.048 |
| Plant organ/tissue × sugar vs. starch |  |  |  |  |  |
| Foliage × soluble sugars | 4.495 | 0.010 | <0.001 | 4.297 | 4.692 |
| Foliage × starch | 0.918 | 0.099 | <0.001 | 0.714 | 1.113 |
| Phloem × soluble sugars | 2.755 | 0.144 | <0.001 | 2.470 | 2.867 |
| Phloem × starch | 2.535 | 0.147 | <0.001 | 2.182 | 2.578 |
| Young branches × soluble sugars | 5.064 | 0.100 | <0.001 | 4.864 | 5.258 |
| Young branches × starch | 1.292 | 0.100 | <0.001 | 1.101 | 1.468 |
| Old branches × soluble sugars | 2.667 | 0.101 | <0.001 | 2.470 | 2.867 |
| Old branches × starch | 2.385 | 0.099 | <0.001 | 2.182 | 2.578 |
| Heartwood × soluble sugars | 1.411 | 0.101 | <0.001 | 1.213 | 1.606 |
| Heartwood × starch | –0.325 | 0.101 | 0.001 | –0.524 | –0.130 |
| Month | 0.216 | 0.022 | <0.001 | 0.174 | 0.259 |
| Conditional *R*<sup>2</sup> | 0.78 |  |  |  |  |
| Marginal *R*<sup>2</sup> | 0.78 |  |  |  |  |
| Random effects: |  |  |  |  |  |
| Site | 0.080 |  |  | 0.000 | 0.148 |
| Residual | 0.933 |  |  | 0.962 | 0.871 |

<sup>a</sup> Model estimates ± SE. *CI*, confidence intervals
<sup>b</sup> Baselines: stemwood, soluble sugars

TNSC concentrations were highest in the wood of young branches, second highest in foliage, stem phloem, and the wood of old branches and much lower in stem heartwood and even lower in stem sapwood (Table 3). The high TNSC concentrations in the wood of young branches and in the foliage were predominantly the result of high sugar concentrations. In the stem phloem, stem sapwood and the wood of old branches, sugars and starch contributed more evenly to the TNSC pool. In heartwood, the TNSC pool was dominated by soluble sugars (Table 3).

**Table 3.**
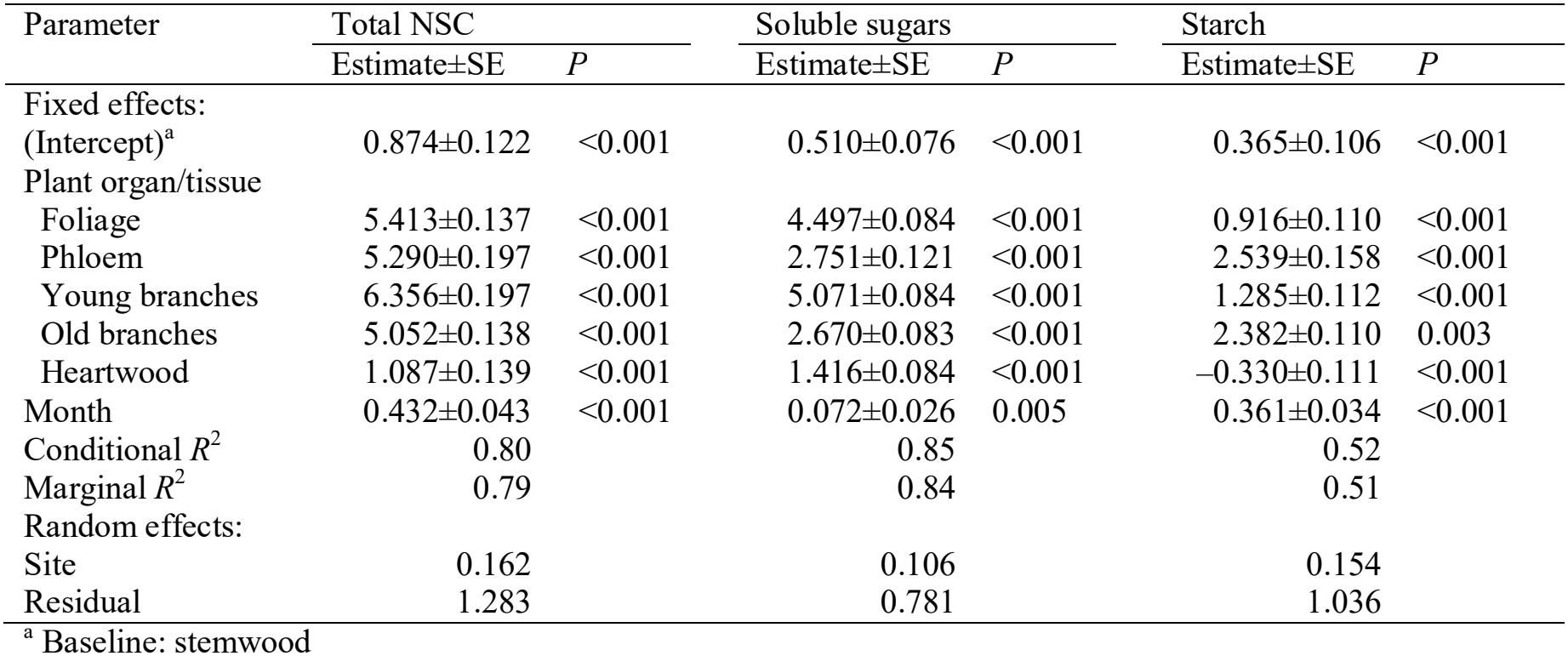
Linear mixed-effects model analyzing the effect of allocation in different plant organs and tissues and of the sampling month on starch concentrations (glucose equivalents).

| Parameter | Total NSC |  | Soluble sugars |  | Starch |  |
|  | Estimate±SE | *P* | Estimate±SE | *P* | Estimate±SE | *P* |
|---|---|---|---|---|---|---|
| Fixed effects: |  |  |  |  |  |  |
| (Intercept)<sup>a</sup> | 0.874±0.122 | <0.001 | 0.510±0.076 | <0.001 | 0.365±0.106 | <0.001 |
| Plant organ/tissue |  |  |  |  |  |  |
| Foliage | 5.413±0.137 | <0.001 | 4.497±0.084 | <0.001 | 0.916±0.110 | <0.001 |
| Phloem | 5.290±0.197 | <0.001 | 2.751±0.121 | <0.001 | 2.539±0.158 | <0.001 |
| Young branches | 6.356±0.197 | <0.001 | 5.071±0.084 | <0.001 | 1.285±0.112 | <0.001 |
| Old branches | 5.052±0.138 | <0.001 | 2.670±0.083 | <0.001 | 2.382±0.110 | 0.003 |
| Heartwood | 1.087±0.139 | <0.001 | 1.416±0.084 | <0.001 | –0.330±0.111 | <0.001 |
| Month | 0.432±0.043 | <0.001 | 0.072±0.026 | 0.005 | 0.361±0.034 | <0.001 |
| Conditional *R*<sup>2</sup> | 0.80 |  | 0.85 |  | 0.52 |  |
| Marginal *R*<sup>2</sup> | 0.79 |  | 0.84 |  | 0.51 |  |
| Random effects: |  |  |  |  |  |  |
| Site | 0.162 |  | 0.106 |  | 0.154 |  |
| Residual | 1.283 |  | 0.781 |  | 1.036 |  |

<sup>a</sup> Baseline: stemwood

### 3.2. Seasonal variability

TNSC concentrations increased over the summer from June to August (Tables 2, 3). This increase was dominantly driven by starch accumulation, but soluble sugar concentrations also increased slightly, but significantly, if regarded across all plant organs and tissues (Table 3). The increase in TNSC concentrations during the summer was steepest and steady across all plot variants in the wood of old branches (Fig. 2c). In young branches, TNSC concentrations increased from June to July and remained on this level in August (Fig. 2b). In the stem phloem and sapwood, there were also trends for increased TNSC concentrations in August compared to June, but these tendencies were only partly steady and significant (Fig. 2d, e). The foliage had a minimum in TNSC concentrations in July (Fig. 2a).

**Fig. 2.**
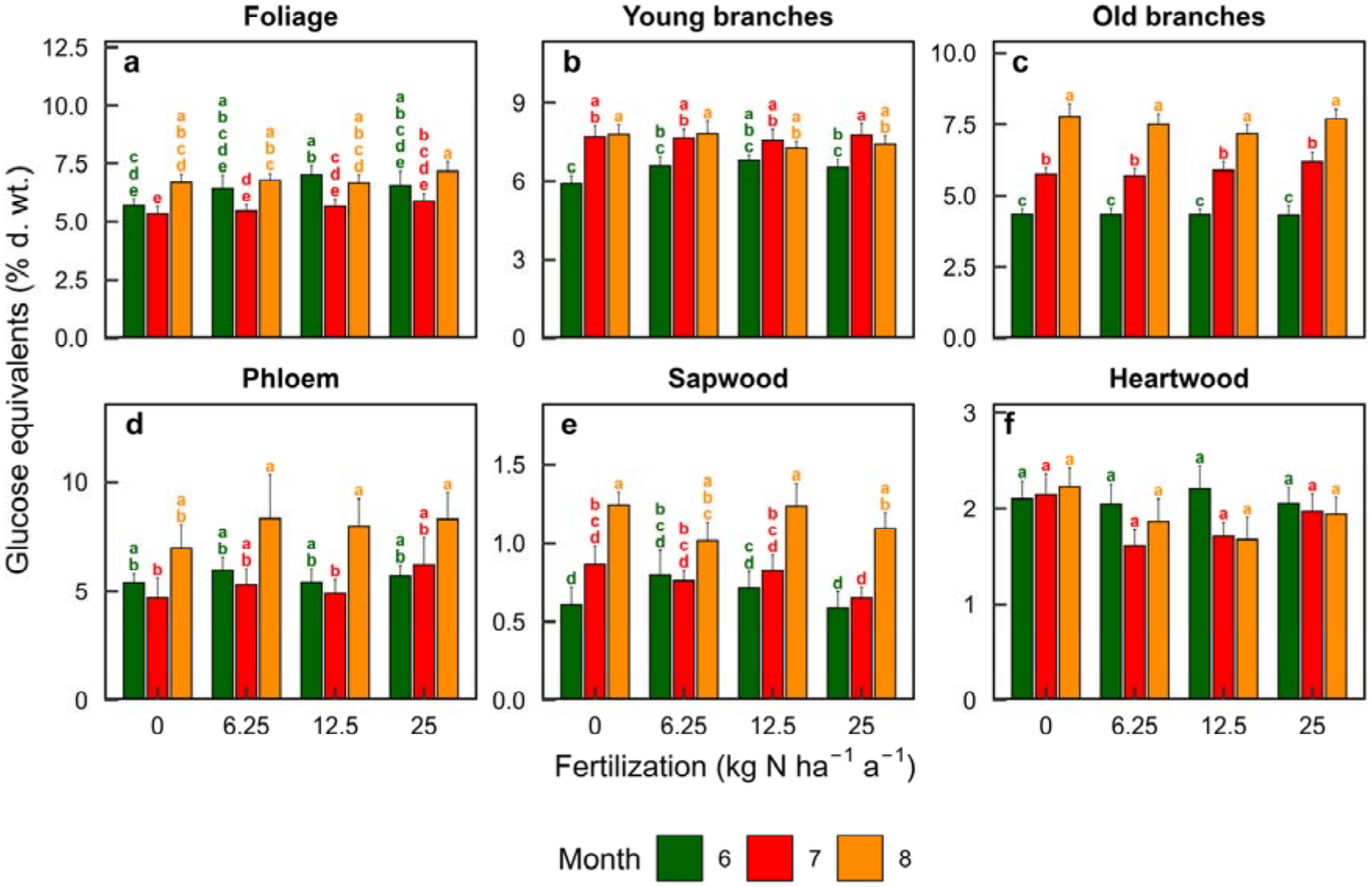
Total NSC (TNSC) concentrations (±SE) in different plant parts and tissues of *Larix sibirica*. Means sharing the same letter within a sub-figure do not differ significantly (*P*≤0.05, Duncan’s multiple range test; *df*_model, error_ = 11, 48).

Though both soluble sugars and starch concentrations increased significantly from June to August, the extent was much higher for starch than for sugars (Table 3). Sugar concentrations increased steadily in the foliage (Fig. 3a), but were constant in the wood of young and old branches (Fig. 3b, c), in the stem phloem (Fig. 3d), and in heartwood (Fig. 3f). In stem sapwood, where the concentration was generally low and did thus not influence the overall trend across plant tissues, sugar concentrations even decreased from June to August (Fig. 3e).

**Fig. 3.**
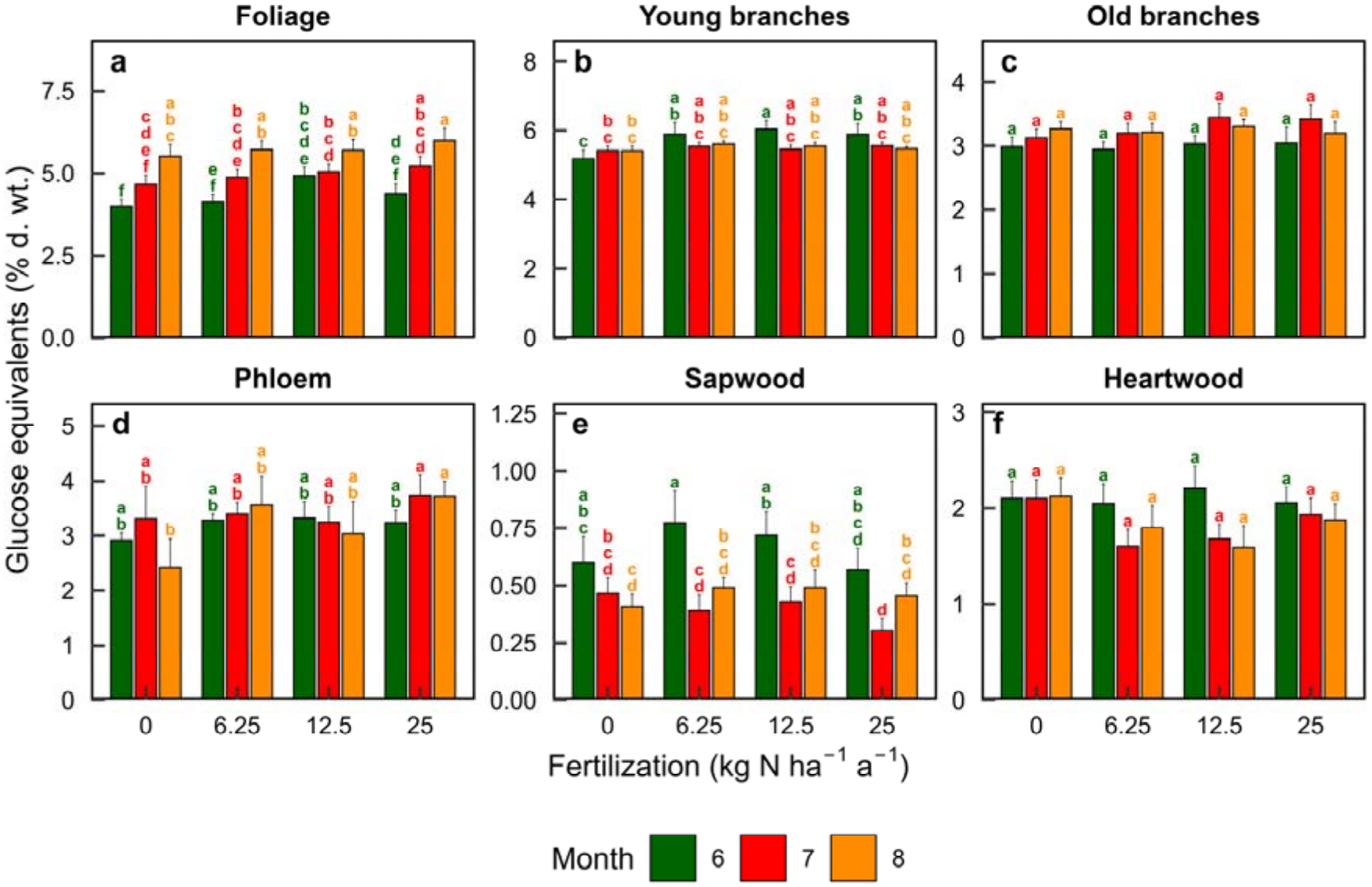
Soluble sugar concentrations (±SE) in different plant parts and tissues of *Larix sibirica*. Means sharing the same letter within a sub-figure do not differ significantly (*P*≤0.05, Duncan’s multiple range test; *df*_model, error_ = 11, 48).

Starch was accumulated over the summer in the wood of stems (Fig. 4e, f) and branches (Fig. 4b, c). In young branches, the increase to the final level was rapid already from June to July (Fig. 4b), whereas it was slower and steady in the other woody tissues. Starch was accumulated at higher concentrations in branches than in stemwood. These increases in starch concentrations over the summer contrast with strong decreases of starch concentrations in the foliage from June to July followed by a slight increase in August (Fig. 4a). Starch concentrations in the stem phloem, sugar concentrations roughly doubled from July to August (Fig. 4d).

**Fig. 4.**
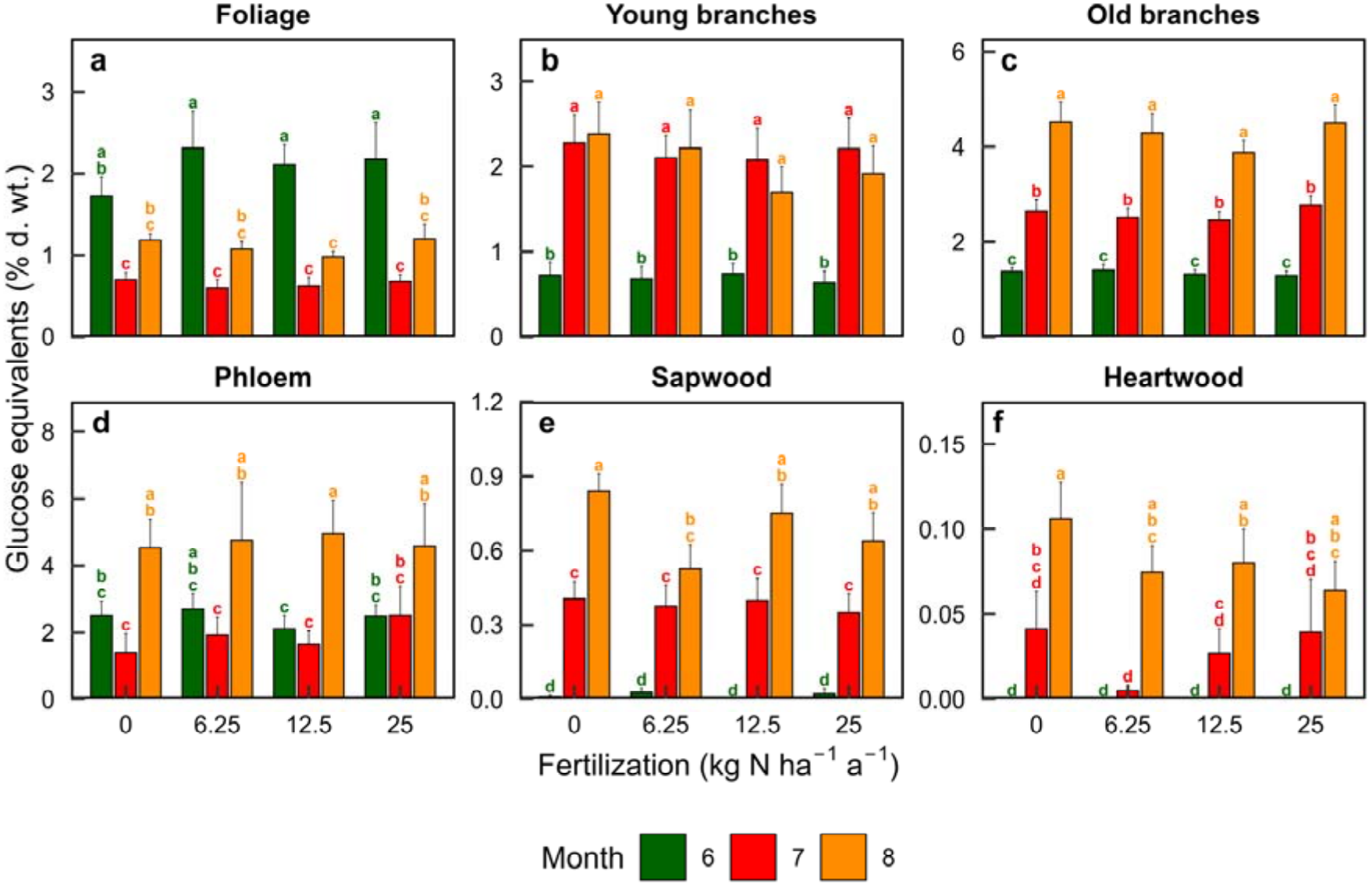
Starch concentrations (±SE) in different plant parts and tissues of *Larix sibirica*. Means sharing the same letter within a sub-figure do not differ significantly (*P*≤0.05, Duncan’s multiple range test; *df*_model, error_ = 11, 48).

### 3.3. Response to N fertilization

N fertilization had a significant effect on the production side of NSC metabolism, as was evidenced by increasing soluble sugar and TNSC concentrations in the foliage with increasing N fertilization from 0 to 25 kg N ha^-1^ a^-1^ (Table 4; Fig. 5). While the significance of this dependency was proven in mixed-effects modeling (*P*=0.01; Table 4), a monthly analysis confirmed a significant relationship for July and August, but (due to a positive outlier in the data) not for June (Fig. 5). If N fertilization was included as a categorial variable in the model, the effect of fertilization on foliar sugar concentrations was significant in the N2 (12.5 kg N ha^-1^ a^-1^) and N3 (25 kg N ha^-1^ a^-1^) treatments (Table 5). In contrast to the foliage, NSC concentrations in the stem phloem were not affected by N fertilization (Tables 4, 5).

**Fig. 5.**
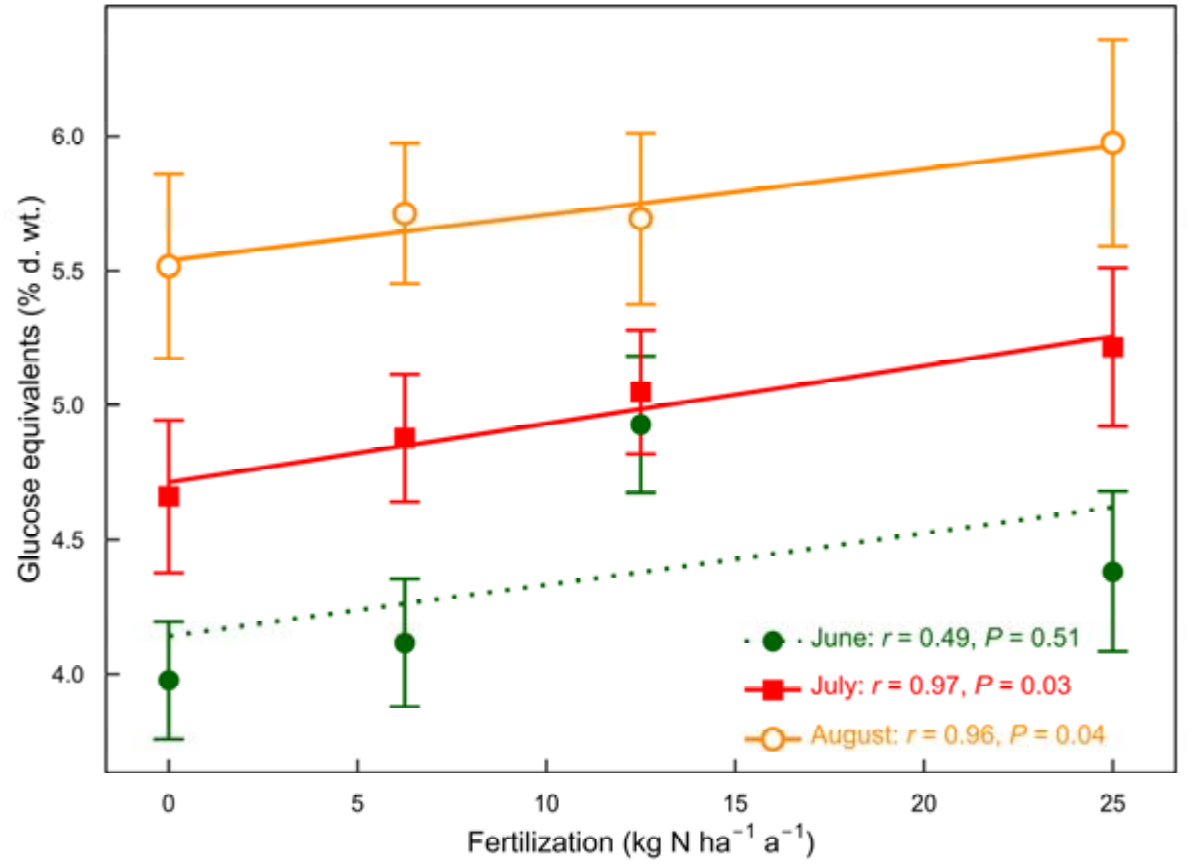
Effect of N fertilization with 0, 6.25, 12.5, and 25 kg N ha^-1^ a^-1^ on foliar concentrations of soluble sugars in *Larix sibirica* in June, July, and August 2025.

**Table 4.** Linear mixed-effects model analyzing the effect of N fertilization (0, 6.25, 12.5, and 25 kg N ha^-1^ a^-1^) and sampling month on NSC concentration (glucose equivalents) in different organs and tissues of *Larix sibirica*.

| Plant organ/tissue | Fraction | Intercept |  | N fertilization |  | Month |  | *R*<sup>2</sup><sub>cond.</sub> | *R*<sup>2</sup><sub>marg.</sub> | σ<sub>Site</sub> | σ<sub>Residual</sub> |
|  |  | Estimate±SE | *P* | Estimate±SE | *P* | Estimate±SE | *P* |  |  |  |  |
|---|---|---|---|---|---|---|---|---|---|---|---|
| Foliage | TNSC | 6.28±0.30 | **<0.001** | 0.22±0.11 | **0.04** | 0.16±0.11 | 0.15 | 0.18 | 0.03 | 0.61 | 1.46 |
|  | Sugars | 5.00±0.23 | **<0.001** | 0.18±0.07 | **0.01** | 0.56±0.08 | **<0.001** | 0.37 | 0.22 | 0.48 | 1.00 |
|  | Starch | 1.28±0.18 | **<0.001** | 0.04±0.07 | 0.52 | –0.40±0.07 | **<0.001** | 0.27 | 0.14 | 0.38 | 0.83 |
| Young branches | TNSC | 7.23±0.28 | **<0.001** | 0.01±0.10 | 0.89 | 0.45±0.10 | **<0.001** | 0.25 | 0.09 | 0.59 | 1.31 |
|  | Sugars | 5.58±0.15 | **<0.001** | 0.09±0.05 | 0.08 | –0.09±0.05 | **0.05** | 0.23 | 0.03 | 0.33 | 0.64 |
|  | Starch | 1.66±0.14 | **<0.001** | –0.07±0.09 | 0.43 | 0.55±0.09 | **<0.001** | 0.21 | 0.17 | 0.24 | 1.17 |
| Old branches | TNSC | 5.25±0.18 | **<0.001** | 0.02±0.10 | 0.87 | 1.79±0.10 | **<0.001** | 0.67 | 0.64 | 0.34 | 1.29 |
|  | Sugars | 3.40±0.13 | **<0.001** | 0.02±0.05 | 0.66 | 0.21±0.05 | **<0.001** | 0.21 | 0.08 | 0.27 | 0.68 |
|  | Starch | 1.85±0.11 | **<0.001** | –0.01±0.08 | 0.95 | 1.57±0.09 | **<0.001** | 0.66 | 0.66 | 0.15 | 1.13 |
| Phloem | TNSC | 5.31±0.41 | **<0.001** | 0.28±0.24 | 0.23 | -0.28±0.38 | 0.46 | 0.18 | 0.04 | 0.61 | 1.46 |
|  | Sugars | 3.68±0.28 | **<0.001** | 0.08±0.16 | 0.60 | 0.56±0.16 | **<0.001** | 0.32 | 0.17 | 0.53 | 1.15 |
|  | Starch | 1.91±0.32 | **<0.001** | 0.16±0.17 | 0.33 | –0.46±0.26 | 0.08 | 0.26 | 0.08 | 0.51 | 1.03 |
| Sapwood | TNSC | 0.87±0.07 | **<0.001** | –0.04±0.03 | 0.18 | 0.19±0.03 | **<0.001** | 0.27 | 0.19 | 0.13 | 0.40 |
|  | Sugars | 0.51±0.04 | **<0.001** | –0.02±0.02 | 0.35 | –0.08±0.02 | **0.001** | 0.12 | 0.07 | 0.07 | 0.31 |
|  | Starch | 0.36±0.06 | **<0.001** | –0.02±0.02 | 0.39 | 0.28±0.02 | **<0.001** | 0.58 | 0.48 | 0.13 | 0.26 |
| Heartwood | TNSC | 1.96±0.16 | **<0.001** | –0.03±0.05 | 0.55 | –0.09±0.05 | 0.09 | 0.20 | 0.02 | 0.33 | 0.69 |
|  | Sugars | 1.93±0.15 | **<0.001** | –0.03±0.05 | 0.58 | –0.12±0.05 | **0.02** | 0.20 | 0.03 | 0.32 | 0.68 |
|  | Starch | 0.03±0.01 | **0.01** | –0.00±0.00 | 0.44 | 0.03±0.00 | **<0.001** | 0.41 | 0.22 | 0.03 | 0.05 |

**Table 5.** Linear mixed-effects model analyzing the effect of N fertilization as categorial variable (N0, N1, N2, N3) and sampling month on NSC concentration (glucose equivalents) in different organs and tissues of *Larix sibirica*.

| Fraction | Intercept |  | N1 |  | N2 |  | N3 |  | Month |  | *R*<sup>2</sup><sub>cond.</sub> | *R*<sup>2</sup><sub>marg.</sub> | σ<sub>Site</sub> | σ<sub>Residual</sub> |
|  | Estimate±SE | *P* | Estimate±SE | *P* | Estimate±SE | *P* | Estimate±SE | *P* | Estimate±SE | *P* |  |  |  |  |
|---|---|---|---|---|---|---|---|---|---|---|---|---|---|---|
| Foliage |  |  |  |  |  |  |  |  |  |  |  |  |  |  |
| TNSC | 5.92±0.35 | **<0.001** | 0.29±0.31 | 0.35 | 0.54±0.31 | 0.08 | 0.62±0.31 | **0.05** | 0.16±0.11 | 0.14 | 0.18 | 0.03 | 0.61 | 1.46 |
| Sugars | 4.71±0.27 | **<0.001** | 0.17±0.21 | 0.41 | 0.51±0.21 | **0.02** | 0.47±0.21 | **0.02** | 0.56±0.08 | **<0.001** | 0.37 | 0.23 | 0.48 | 1.00 |
| Starch | 1.20±0.22 | **<0.001** | 0.12±0.19 | 0.54 | 0.03±0.19 | 0.86 | 0.15±0.20 | 0.45 | –0.40±0.07 | **<0.001** | 0.27 | 0.14 | 0.38 | 0.92 |
| Young branches |  |  |  |  |  |  |  |  |  |  |  |  |  |  |
| TNSC | 7.14±0.33 | **<0.001** | 0.20±0.28 | 0.48 | 0.06±0.28 | 0.82 | 0.10±0.28 | 0.74 | 0.45±0.10 | **<0.001** | 0.25 | 0.09 | 0.59 | 1.31 |
| Sugars | 5.34±0.17 | **<0.001** | 0.33±0.14 | **0.02** | 0.34±0.13 | **0.01** | 0.29±0.14 | **0.03** | –0.10±0.05 | **0.04** | 0.25 | 0.05 | 0.33 | 0.63 |
| Starch | 1.80±0.21 | **<0.001** | –0.12±0.25 | 0.62 | –0.28±0.25 | 0.26 | –0.19±0.26 | 0.45 | 0.55±0.09 | **<0.001** | 0.21 | 0.18 | 0.24 | 1.18 |
| Old branches |  |  |  |  |  |  |  |  |  |  |  |  |  |  |
| TNSC | 5.37±0.25 | **<0.001** | –0.23±0.28 | 0.41 | –0.24±0.28 | 0.39 | –0.01±0.28 | 0.99 | 1.79±0.10 | **<0.001** | 0.67 | 0.64 | 0.34 | 1.29 |
| Sugars | 3.38±0.16 | **<0.001** | –0.03±0.14 | 0.81 | 0.11±0.15 | 0.46 | 0.04±0.15 | 0.81 | 0.21±0.05 | **<0.001** | 0.21 | 0.08 | 0.27 | 0.68 |
| Starch | 1.99±0.18 | **<0.001** | –0.19±0.24 | 0.42 | –0.35±0.24 | 0.15 | –0.04±0.24 | 0.88 | 1.57±0.09 | **<0.001** | 0.66 | 0.66 | 0.14 | 1.13 |
| Phloem |  |  |  |  |  |  |  |  |  |  |  |  |  |  |
| TNSC | 4.91±0.58 | **<0.001** | 0.59±0.66 | 0.37 | 0.11±0.66 | 0.87 | 0.91±0.66 | 0.17 | –0.28±0.38 | 0.46 | 0.20 | 0.06 | 0.60 | 1.48 |
| Sugars | 3.53±0.39 | **<0.001** | 0.16±0.45 | 0.72 | 0.21±0.44 | 0.63 | 0.23±0.43 | 0.59 | 0.56±0.16 | **<0.001** | 0.30 | 0.16 | 0.53 | 1.17 |
| Starch | 1.70±0.42 | **<0.001** | 0.37±0.46 | 0.43 | –0.06±0.46 | 0.30 | 0.55±0.46 | 0.24 | –0.46±0.27 | 0.09 | 0.27 | 0.10 | 0.51 | 1.04 |
| Sapwood |  |  |  |  |  |  |  |  |  |  |  |  |  |  |
| TNSC | 0.91±0.09 | **<0.001** | –0.05±0.08 | 0.52 | 0.02±0.08 | 0.84 | –0.13±0.08 | 0.14 | 0.20±0.03 | **<0.001** | 0.28 | 0.19 | 0.13 | 0.39 |
| Sugars | 0.49±0.06 | **<0.001** | 0.06±0.07 | 0.40 | 0.05±0.07 | 0.43 | –0.05±0.07 | 0.49 | –0.08±0.02 | **<0.001** | 0.13 | 0.08 | 0.07 | 0.32 |
| Starch | 0.42±0.07 | **<0.001** | –0.11±0.06 | **0.05** | –0.04±0.06 | 0.53 | –0.08±0.06 | 0.17 | 0.28±0.02 | **<0.001** | 0.59 | 0.48 | 0.13 | 0.26 |
| Heartwood |  |  |  |  |  |  |  |  |  |  |  |  |  |  |
| TNSC | 2.16±0.18 | **<0.001** | –0.32±0.15 | **0.03** | –0.30±0.15 | **0.04** | –0.16±0.15 | 0.28 | –0.09±0.05 | 0.09 | 0.22 | 0.04 | 0.33 | 0.68 |
| Sugars | 2.12±0.18 | **<0.001** | –0.30±0.14 | **0.05** | –0.29±0.14 | **0.05** | –0.15±0.14 | 0.31 | –0.12±0.05 | **0.02** | 0.23 | 0.05 | 0.33 | 0.68 |
| Starch | 0.04±0.01 | **0.001** | –0.02±0.01 | **0.03** | –0.01±0.01 | 0.25 | –0.01±0.01 | 0.18 | 0.02±0.00 | **<0.001** | 0.42 | 0.23 | 0.03 | 0.05 |

Soluble sugar concentrations in the wood of young branches were significantly increased in the N1 (6.25 kg N ha^-1^ a^-1^), N2, and N3 treatments compared to the not fertilized control plots (N0) (Table 5). This positive effect of N fertilization did not affect TNSC concentrations, as the starch concentration showed an insignificant opposite trend (Table 5). For the wood of old branches and stems, the estimates in the regression models were negative in several cases (Tables 4, 5). Yet, the effects became only significant for heartwood (TNSC, sugars, starch in N1; TNSC, starch in N2) and for starch (N1) in sapwood (Table 5).

## 4. Discussion

### 4.1. Positive effects of N fertilization on NSC concentrations in needles and young branches

N fertilization with doses of 6.25, 12.5, and 25 kg N ha^-1^ a^-1^ had a clear effect on NSC concentrations on the production side of NSC metabolism, as was demonstrated by the increase in soluble sugar concentrations in the foliage from 0 to 25 kg N ha^-1^ a^-1^. The steadiness of the increase in July and August gave proof of a dose-effect relationship between N fertilization and foliar sugar concentrations, indicating that the CO_2_ assimilation in *L. sibirica* at the drought-limited southern edge of the boreal forest in Mongolia is co-limited by low N availability. These results are consistent with increases in foliar soluble sugar concentrations due to N fertilization in a meta-analysis of 30 forests from warmer climatic (mainly temperate and subtropical) regions (Zhou et al. 2025).

In our data, foliar sugar concentrations in N2 (12.5 kg N ha^-1^ a^-1^) reached the higher level of July already in June (Fig. 5). This positive outlier could theoretically be an artifact, but we suppose that it is more likely the result of particularly high CO_2_ assimilation in the newly unfolded needles in the early growing season (budbreak of *L. sibirica* in usually in late May in Mongolia) at this N fertilization level. Evidence from CO_2_/H_2_O gas exchange measurements from the DryBoreal-LTNE field sites supports this assumption (Dulamsuren et al. 2026). These measurements showed significant maxima in net photosynthesis, photosynthetic capacity and water-use efficiency in N2, suggesting that the fertilization level of 12.5 kg N ha^-1^ a^-1^ was most beneficial to *L. sibirica* in terms of generating high photosynthetic capacity and balancing photosynthesis and respiration for N uptake and maintenance (Amthor 2000; Garcia et al. 2023). An insignificant trend for higher sugar concentrations in the stem phloem in June compared to July in N2, but not in N1 and N3 (Fig. 3d) is also consistent with this assumption, but is of course not conclusive because of the lacking statistical significance.

The lack of significant responses of NSC concentrations in the stem phloem to N fertilization suggests that the increase in foliar NSC does not lead to an overall increase in assimilate availability in the entire tree, but that the additional assimilates are allocated to specific sinks within the *L. sibirica* trees (Qi et al. 2026). Generally, growth and respiration are more strongly prioritized in the utilization of additional assimilates in response to N fertilization in trees than allocation to storage as NSC (Li et al. 2020). One allocation priority is obviously soluble sugar allocation to the wood of young distal branches, as we observed significantly increased concentrations across all fertilization treatments. Young distal branches are considered to represent primary storage places for assimilates during the growing season, where NSC are store for days, whereas they are removed from the foliage within hours after production in the Calvin cycle (Hartmann & Trumbore 2016).

### 4.2. Reduced long-term NSC storage due to N fertilization

Most regression coefficients quantifying the effect of N fertilization on NSC concentrations in the wood of old branches and in stemwood were negative. Significant negative effects were found for stem heartwood (N1, N2) and sapwood (N1). The wood of old proximal branches and stemwood represent tissues used for long-term NSC storage for months and years (Hartmann & Trumbore 2016; Herrera-Ramírez et al. 2020). Consistent with earlier findings (Dulamsuren et al. 2023a), most NSC in the stem of *L. sibirica* is allocated as soluble sugars to the heartwood, where it is stored in ray parenchyma (Furze et al. 2020; Chin et al. 2026).

Since the increased NSC concentrations in the foliage and young distal branches gave evidence of a stimulation of CO_2_ assimilation by N fertilization, the lacking increase and partly even decrease in NSC concentrations in tissues dedicated to long-term NSC storage suggests that some of the NSC pool in stems and old branches in *L. sibirica* results from N limitation under the natural level of N availability in the not fertilized forests. In general, NSC concentrations can increase due to increase in CO_2_ assimilation and limitations that inhibit the immediate use of assimilates for in growth and respiration (Hoch et al. 2002). With improved N availability, the observed decreases in stemwood sugars and starch point to the mobilization of NSC from the long-term pool in order to meet the respiratory costs of increased N uptake especially under low N fertilization (Garcia et al. 2023) and to provide C for increases in growth or the synthesis of chlorophylls and proteins. While we have not yet any data demonstrating increased growth in *L. sibirica* at the DryBoreal-LTNE field sites, we could show increases in *A*_max_ due to N fertilization, which indicates the use of N and C for chlorophyll and protein synthesis (Dulamsuren et al. 2026). It is likely to assume that there was first an initial increase in net photosynthesis driven by N-induced increases in *g*_s_ (Guo et al. 2003; Tsay et al. 2007), which was subsequently used to build higher *A*_max_ as part of a positive feedback using the surplus of N from fertilization and C from both increased CO_2_ assimilation and the mobilization of NSC reserves.

Prioritization of assimilate use for biomass production (Li et al. 2020; Qi et al. 2026) and for growth and maintenance respiration (Amthor 2000; Uscola et al. 2015) is common in trees. However, *L. sibirica*, which is specialized to dry and cold environments in southern boreal forests under highly continental climate, is also known to maintain high constitutive soluble sugar levels at the cost of growth for osmoregulation (Dulamsuren et al. 2023a; Dulamsuren 2026). This behavior is consistent with findings from other late-successional tree species (Wiley et al. 2013; Puri et al. 2015), whereas early-successional *Betula platyphylla*, which co-occurs as a pioneer in *L. sibirica* forests has a significantly higher allocation priority to growth than to NSC pools (Dulamsuren et al. 2023a).

### 4.3. NSC allocation to different plant organs and tissues and seasonal variation

We could observe general trends with respect to seasonal changes in NSC concentrations and to the allocation of sugars and starch in different plant organs and tissues. These patterns are attributable to the fact that NSC are accumulated during the growing season and stored over winter for the use for the production of new foliage and woody biomass in the following spring (Hoch et al. 2003; Arzac et al. 2026). Maximum concentrations of soluble sugars in June in the stem sapwood most likely represent sugars that are mobilized for wood formation (Oberhuber et al. 2011; Michelot et al. 2012; Qian et al. 2025). Transient declines in starch concentration in foliage and stem phloem in July could be due to more frequent stomatal closure during hot weather with high VPD, as Mongolia’s climate is characterized by a marked temperature (but also precipitation) maximum in July (Dulamsuren et al. 2009; Dulamsuren 2026).

## 5. Conclusions

Our observations provided strong evidence that the studied southern boreal forests of *L. sibirica* are co-limited by N availability despite drought limitation. That these findings were obtained already in samples of the second year of Dry Boreal Forest Long-Term Nitrogen Fertilization Experiment (DryBoreal-LTNE) suggest a major role of N limitation in the C metabolism of *L. sibirica* in these forests, which adds to the control by Mongolia’s extreme climate with low and variable precipitation, prevailing subzero mean temperatures, and high seasonal temperature extremes. Nevertheless, we could only partly confirm our hypotheses: Increasing foliar NSC concentrations driven by increased concentrations of soluble sugars with increasing N fertilization (0, 6.25, 12.5, 25 kg ha^-1^ a^-1^) demonstrate that N-induced increases in stomatal conductance (*g*_s_) were translated into increased assimilate stocks. While this confirmed our first hypothesis, it did not affect NSC concentrations in the stem phloem contrary to the first hypothesis.

The second hypothesis that N fertilization would increase NSC concentrations even in the wood was only confirmed for young distal branches, where NSC are stored for hours after CO_2_ assimilation. Otherwise, NSC concentrations remained unchanged or even decreased in old branches, stem sapwood and heartwood, where NSC are stored for timespans of months to years. These decreases, which were significant at 6.25 and 12.5 kg N ha^-1^ a^-1^ only, can be interpreted as the result of N limitation in the not fertilized forests. NSC were apparently mobilized to cover the metabolic costs of N uptake, to synthesize chlorophylls and proteins and eventually for growth. Conversely, this means that NSC accumulation in stem and branch wood prior to N fertilization was partly the result of N limitation.

## Acknowledgments

We are thankful to the Forest Office (Mr. D. Batbaatar, Mr. B. Tseveldorj) in Jargalant, Arkhangai district, Mongolia for multiple support during field work and the permission to set up the DryBoreal Forest-LTNE field sites.

## CRediT authorship contribution statement

**Choimaa Dulamsuren:** Conceptualization, Methodology, Investigation, Data curation, Formal analysis, Writing – original draft, Writing – Review & Editing, Funding acquisition. **Dugersuren Amarjargal:** Investigation. **Gurbazar Byamba-Yondon:** Investigation.

## Data availability statement

Data will be made available on Zenodo after acceptance.

